# Small-molecule remodeling of tau aggregation to attenuate neurotoxicity

**DOI:** 10.64898/2026.12.29.777230

**Authors:** Antonio Javier Franco Aguado, Joseph D. Quick, Caleb Hernes, Ifra Saifi, Jialiu Zeng, Chih Hung Lo

## Abstract

Tau paired helical filaments (PHF) and neurofibrillary tangles are characteristic histopathological hallmarks of Alzheimer’s disease (AD) and tauopathies. Although tau fibrils contribute to neurotoxicity and pathological propagation, certain fibrillar states may be inert and could attenuate neurotoxicity by sequestering toxic oligomeric intermediates. This highlights the therapeutic potential of both inhibiting tau aggregation and remodeling tau assembly toward less or non-toxic states. In this study, we developed an in-silico drug discovery pipeline using a structure of brain-derived PHF from AD patients to identify small molecules that inhibit or remodel tau aggregation. Virtual screening and molecular docking of 600 compounds from the NIH Clinical Collection identified three small molecules, risperidone, epirubicin, oxytetracycline, that interact with the inter-protofilament cleft and the C-shaped pocket within the tau assembly. Molecular dynamics (MD) simulation suggested that epirubicin and oxytetracycline inhibit tau aggregation whereas risperidone promotes its assembly as characterized by hydrogen-bonding interactions. Complementary experimental validation demonstrated that epirubicin and oxytetracycline reduce fluorescence resonance energy transfer (FRET) signal in tau biosensor cells, inhibit tau aggregation, and attenuate tau-induced toxicity in SH-SY5Y cells. In contrast, risperidone increases FRET signal and enhances tau aggregation while promoting cell viability, suggesting that remodeling tau assembly toward less or non-toxic states that potentially sequester toxic oligomers may represent a novel neuroprotective mechanism. Pharmacological analysis shows that risperidone has the most favorable druglike properties, including blood-brain barrier permeability, supporting further preclinical evaluation with strong therapeutic potential. This drug discovery pipeline could be expanded to screen brain-penetrant compound libraries and applied to target other intrinsically disordered proteins implicated in neurodegenerative diseases.

## Introduction

Alzheimer’s disease (AD) and related dementias are the seventh leading cause of death worldwide [1], and affect more than 50 million people, yet effective treatments remain limited [2]. AD is the most prevalent tauopathy, characterized by the accumulation of tau inclusions, including paired helical filaments (PHFs) and neurofibrillary tangles (NFTs), in affected brain regions [3]. Tau is an intrinsically disordered protein that normally regulates microtubule stability and axonal transport [4]. Under pathological conditions, tau detaches from microtubules, misfolds, and accumulates in the cytosol, initiating a cascade of aggregation involving oligomer formation and subsequent fibrillization into PHFs and NFTs [5–7]. These aggregates disrupt microtubule stability [8], impair cellular proteostasis [9,10], compromise neuronal function [3], promote neuroinflammation [11,12], and ultimately contribute to neuronal death. They can also act as seeds to induce further tau misfolding and propagate pathology between cells [13]. The strong correlation between tau pathology and cognitive impairment further highlights its role in AD progression [14]. However, not all tau assemblies are necessarily toxic with emerging evidence suggesting that certain fibrillar states may be relatively inert or even protective by sequestering toxic oligomeric intermediates [6,15,16]. This raises the possibility of mitigating tau-associated neurotoxicity not only by inhibiting aggregation but also by remodeling tau assemblies toward less or non-toxic states [16,17].

To date, among more than 150 disease-modifying therapies under clinical developments for AD, only about 10% of them are tau-focused with the majority being disease-targeted biologics [18]. This suggests a critical need to discover novel small-molecule inhibitors and remodelers of tau aggregation that have potential to advance through the AD drug development pipeline [19]. The failure of clinical trials and lack of effective therapeutics for AD have been attributed to the heterogeneity of toxic tau species, both oligomers and fibrils [6,20], which remains to be resolved. While therapeutic strategies that prevent, delay or disrupt the formation of tau aggregates remain attractive, remodeling tau aggregates into inert or non-toxic conformations is underexplored and represents emerging approaches to attenuate tau-induced neurotoxicity as well as their spreading capacity. A promising approach will be to take advantage of the available structures of tau assemblies [21,22] to deepen our understanding of the vulnerable regions that might have an increased targeting efficiency, with the goal of rationally maximizing the efficiency of inhibitors or remodelers of tau aggregation.

A prominent cryogenic electron microscopy (cryo-EM) structure of tau assembly is the brain-derived PHF from AD patients (PDB: 5O3L) [21], which suggests that pathological tau assembly possesses an extensive network of polarized hydrogen bonds forming along the protomer axis as well as steric zipper interactions stacking up β-sheets from different chains contributing to their stability. The tremendous stability of tau assemblies has been attributed to their insolubility as well as seeding capacity [23,24]. Importantly, the available structures of tau assemblies present the opportunity to investigate the potential binding hotspots and interactions of known or new modulators with pathogenic tau assemblies computationally [25] or experimentally [26]. A recent study obtained the structure of AD brain-derived tau fibrils bound to epigallocatechin gallate (EGCG) as a small-molecule inhibitor [26]. Although EGCG demonstrates efficacy in inhibiting or disrupting tau aggregation, its therapeutic application is limited by broad target promiscuity [27], limited tau selectivity [28], the energetic stability of mature assemblies [29], and the potential generation of highly seeding-competent tau species [30]. These challenges highlight the need for alternative strategies that inhibit or remodel tau aggregation toward inert or non-toxic states that can be either on- or off-pathway species, thus attenuating neurotoxicity.

In this study, we developed an in-silico drug discovery pipeline integrating molecular docking, virtual screening of a compound library, and molecular dynamics (MD) simulation based on an existing structure of AD brain-derived tau assembly, combined with tau fluorescence resonance energy transfer (FRET) biosensor, protein aggregation assays, and cell viability assays to evaluate the functional effects of tau-targeting compounds. Using EGCG and MK-886 as positive controls for aggregation inhibition and remodeling, respectively, we identified three new small molecules, epirubicin, risperidone, and oxytetracycline, that target the inter-protofilament cleft (IPC) and the C-shaped pocket (CSP), two key interaction interfaces within the tau assembly. MD simulation and experimental validation revealed their distinct effects on tau aggregation. Epirubicin and oxytetracycline reduce FRET signal, inhibit tau aggregation, and attenuate tau-induced toxicity in SH-SY5Y cells. In contrast, risperidone increases FRET signal and tau aggregation while improving cell viability, suggesting that remodeling the tau assembly toward less or non-toxic states that sequester toxic oligomers may offer an alternative neuroprotective mechanism and therapeutic strategy. This drug discovery pipeline could be extended to discover novel modulators of other intrinsically disordered proteins implicated in neurodegenerative diseases.

## 2. Materials and Methods

### 2.1. Active sites prediction, molecular docking, and virtual screening

The active sites of the tau assembly (PDB ID: 5O3L) [21] were predicted using the computed atlas of surface topography of proteins (CASTp) server [31]. The CASTp server identifies binding pockets as active sites and predicts the key amino acids for potential binding interactions. Molecular docking was conducted using the tau assembly (PDB ID: 5O3L) [21] downloaded from RCSB Protein Data Bank. The 3D structures for all small-molecule ligands were obtained from PubChem database. Both the protein and ligand preparations were performed using Autodock MGL tools [32].

Briefly, the tau structure was prepared by removing molecules such as water molecules that might interfere with docking, followed by the addition of polar hydrogen, which are critical for defining hydrogen bonds and charge distributions. Kollman charges are also assigned to the protein as they are partial atomic charges required by docking to compute molecular interactions. Generation and parameterization of docking grid as well as the molecular docking process were conducted using AutoDock Vina [33], following previously established protocols [34]. Virtual screening was carried out using PyRx software [35]. 3D conformations of the 600 compounds in the NIH Clinical Collection were generated and energy-minimized using Open Babel [36] with the Universal Force Field (UFF) [37] implemented in PyRx followed by molecular docking. The top docked pose of selected protein-ligand complexes was produced using PyMOL software with protein-ligand interactions at the residue level visualized on a 2D interaction map using the Discovery Studio visualizer.

### 2.2. Molecular dynamics (MD) simulation

MD simulations were carried out using GROMACS [38] at the Zest Cluster from Syracuse University. The small molecules were processed and parametrized using CGenFF server [39]. The system size was a rhomboid calculated to be 157 Å. The force field used was CHARMM36m for a better understanding of dynamics and ensembles of intrinsically disordered proteins, and suitable to replicate the behavior of aggregation [40]. The system was solvated using a 0.15M concentration of NaCl and TIP3P water molecule model. After steepest-descent minimization (tolerance 100 kJ mol⁻¹ nm⁻¹), the system was equilibrated for 5 ns in the NVT ensemble at 310 K (Berendsen thermostat) and then for 5 ns in the NPT ensemble at 1 atm (Parrinello-Rahman barostat). A 2 fs time step was used, with bonds constrained by LINCS. Lennard-Jones and short-range electrostatic interactions were cut off at 1.2 nm, and long-range electrostatics were treated with particle mesh Ewald (0.1 nm grid spacing). All analysis of the 50 ns results was carried out using GROMACS built-in tools and MDAnalysis [41].

### 2.3. Structural analysis of MD trajectories and 3D map classification

Hydrogen bonds (H-bond) between protein atoms were counted over time with a cutoff hydrogen-donor-acceptor angle of 35° and cutoff distance of 3.5Å, and values are reported as mean ± SD over the trajectory. Residue-level flexibility was quantified as the root-mean-square fluctuation (RMSF) of Cα atoms after least-squares superposition of the entire tau assembly onto the starting structure. Because the assembly contains repeated, equivalent chains (residues 306-378 in each), RMSF values were averaged across chains for each residue to give one profile per compound. The global mean RMSF captures overall softening, and ΔRMSFi = RMSFi − mean RMSF describes redistribution of flexibility along the sequence. Heterogeneity was summarized as the variance of ΔRMSF, Var = (1/N) Σi (ΔRMSFi)², and the mean absolute deviation. Solvent-accessible surface area (SASA) was computed with GROMACS using the built-in Eisenhaber algorithm with a probe distance of 0.14 nm. Molecular systems were mapped within a 3D feature space integrating structural descriptors derived from MD simulation. We selected three parameters for analysis, including mean solvent-accessible surface area (SASA, nm²), mean H-bond count, and H-bond drift (bonds/ns). H-bond drift was calculated as the slope of a linear regression of H-bond count against simulation time, with negative and positive values indicating a net decrease or increase in hydrogen bonding, respectively. These descriptors were represented along the X-, Y-, and Z-axes, respectively, to visualize differences in solvent exposure, H-bond network organization, and temporal stability across molecular systems. Untreated tau served as the control reference for evaluating compound-induced structural and conformational changes.

### 2.4. Prediction of physicochemical and pharmaceutical parameters

The structures of the positive controls (EGCG and MK-886) and the top hit compounds (epirubicin, risperidone, and oxytetracycline) were retrieved as canonical SMILES from the PubChem database. The salt counterions were removed before analysis. Physicochemical descriptors, pharmacokinetic properties and drug-likeness were predicted with the SwissADME web server [42]. SwissADME generated the bioavailability radar plots which assess lipophilicity, size, polarity, solubility, saturation and flexibility against the calculated optimal ranges. SwissADME also provided prediction of pharmaceutical parameters, including bioavailability, P-gp substrate, gastrointestinal (GI) absorption, and blood-brain barrier (BBB) permeability.

### 2.5. Pharmacophore similarity analysis

Custom 3D pharmacophore-distance similarity was calculated using RDKit [43]. Molecules were generated from SMILES, protonated with explicit hydrogens and embedded into 3D using ETKDGv3 [44]. Fifty conformers were generated per ligand using a fixed random seed of 42 and a pruning threshold of 0.5 Å. Conformers were minimized using UFF, using a maximum of 1000 optimization iterations. The lowest-energy conformer was retained for analysis. Pharmacophore features were assigned using RDKit BaseFeatures definitions and included H-bond donors, H-bond acceptors, aromatic features, hydrophobic features, positively ionizable groups and negatively ionizable groups. Multi-atom features were represented by their geometric centroids. All pairwise distances between pharmacophore features were calculated, encoded by unordered feature-pair labels, and discretized into 1 Å bins. Feature pairs separated by more than 20 Å were excluded. The resulting sparse feature-distance fingerprints were compared using cosine similarity [45], yielding a scaffold-independent measure of 3D pharmacophore organization. These metric captures scaffold-independent similarity by comparing the spatial arrangement of interaction-capable chemical features rather than relying solely on 2D substructure overlap.

### 2.6. Fluorescence resonance energy transfer (FRET) assay

The FRET assay was performed by transient transfection of HEK293 cells in 6-well plate using 2N4R tau-GFP (donor) and tau-RFP (acceptor). HEK293 cells were cultured in phenol red-free Dulbecco’s Modified Eagle Medium with glutamine and sodium pyruvate (Gibco #11965-092) supplemented with 10% heat-inactivated fetal bovine serum (Gibco #16140-071) and 100 U/mL of penicillin and 100 μg/mL of streptomycin (Gibco #15140-122). Cell cultures were maintained in an incubator at 37 °C with 5% CO_2_ (Thermo Scientific, Forma Series II Water Jacket CO_2_ Incubator). A donor-only (0.2 µg) and donor (0.2 µg)/acceptor (1.8 µg) FRET pair DNAs at 1:9 ratio was used in transient transfection using Lipofectamine 3000 and Opti-MEM Reduced Serum Medium (Thermo Fisher scientific #31985070). The tau FRET biosensor has been applied in our previous high-throughput screening studies [16,46].

The concentration of the compounds used was at 10 µM. For FRET measurements using steady state fluorescence intensity, GFP signal (excitation/emission wavelength 490 nm/520 nm), RFP signal (excitation/emission wavelength 555 nm/585 nm), and FRET signal (excitation/emission wavelength 490 nm/585 nm) were acquired using a Tecan Infinite M Plex Microplate Reader followed previous established protocols [47].

### 2.7. Thioflavin-T (ThT) assay

Recombinant human K18 repeat-domain (RD) tau (ACROBiosystems #TAU-H51H4), also known as the tau PHF core protein, was used to study protein aggregation. Thioflavin-T (ThT, Sigma #T3516) was dissolved in PBS buffer to make a stock solution of 1 mM. The samples for ThT measurements were prepared by mixing 25 µl of 20 µM of ThT with 25 µl of 20 µM tau proteins, resulting in final concentrations of 10 µM ThT and 10 µM tau protein. Heparin (0.4 mg/mL, Sigma-Aldrich #H3393) and DTT (5 mM, Sigma-Aldrich #D0632) were added to the samples, together with a control without heparin. The samples were treated with respective compounds at 100 µM with DMSO (Sigma-Aldrich #8418) as a control. The samples containing ThT and K18 tau protein were transferred to a black 96-well non-binding surface microplate with clear bottom (Corning #3655) and incubated with shaking at 1000 rpm and at a temperature of 37°C (Eppendorf, ThermoMixer-C) for 120 hours. The endpoint ThT fluorescence of the samples was measured by a Tecan Infinite M Plex Microplate Reader with excitation filter of 440 nm and emission filter of 480 nm.

### 2.8. Cell viability assay

SH-SY5Y cells were cultured in phenol red-free Dulbecco’s Modified Eagle Medium/F-12 (Gibco #21041-025) supplemented with 10% heat-inactivated fetal bovine serum (Gibco #16140-071), 100 U/mL of penicillin and 100 μg/mL of streptomycin (Gibco #15140-122), and 2 mM L-Glutamine (Gibco #25030-149). Cell cultures were maintained in an incubator at 37 °C with 5% CO_2_ (Thermo Scientific, Forma Series II Water Jacket CO_2_ Incubator). Cell viability was measured using the MTT (3-(4,5-Dimethylthiazol-2-yl)-2,5-Diphenyltetrazolium Bromide) assay kit (Thermo Fisher scientific #M6494). SH-SY5Y cells were plated at a density of 3 x 10^4^ cells/well in a 96-well plate for 24 hours followed by treatments with shaken K18 tau proteins with and without compound treatment at a final concentration of 10 µM for another 24 hours. To prepare for assay measurement, the cell culture media was removed and 100 μl of MTT reagent was added to all wells followed by incubation for 3 hours in 37 °C with 5% CO_2_. After incubation, the MTT reagent was removed and replaced with DMSO. The plate was then subjected to absorbance measurement at 540 nm using a Tecan Infinite M Plex Microplate Reader. The absorbance intensity is directly correlated with cell viability.

### 2.9. Statistical analysis

Data are presented as mean and standard deviation. Statistical significance of all experiments was determined by one-way ANOVA with post hoc Tukey’s test for multiple comparisons using GraphPad Prism software. Comparisons with *P*<0.05 were considered statistically significant. GraphPad Prism illustration was used with \**P*<0.05, \*\**P*<0.01, \*\*\**P*<0.001, and \*\*\*\**P<*0.0001.

## 3. Results

### Defining molecular interaction sites within tau assembly and identification of small-molecule modulators of tau aggregation

We selected the AD brain-derived PHF (PDB: 5O3L) [21] from available tau structures to examine the molecular interaction sites. Inhibitor binding to this tau assembly has been demonstrated [26], supporting its use as a template for molecular docking, virtual screening, and remodeling analyses. We applied the tau protomers and predicted the molecular interaction sites using the computed atlas of surface topography of proteins (CASTp) [31]. Based on the CASTp results, we identified two symmetrical binding sites within the tau assembly, namely the inter-protofilament cleft (IPC) and the C-shaped pocket (CSP) (**Fig. 1A**). The IPC comprises two symmetry-related cavities located at the interface between protofilaments with a surface area of ∼300 Å^2^ and a volume of ∼200 Å^3^, composing of residues His329, Lys331, Glu338, Val339, and Lys340 (**Fig. 1B-C**), consistent with a more solvent-exposed, interface-defined binding environment. This site has been reported to be occupied by EGCG, a known inhibitor that prevents the aggregation of monomeric tau and disrupts preformed tau fibrils [6,26,48]. The CSP is larger with a surface area of ∼1700 Å^2^ and a volume of ∼4200 Å^3^ and lined by 16 residues, Arg349 to Lys375 (**Fig. 1B-C**). Its deeper cavity offers hydrophobic contacts (Val350, Pro364, Ile360, Ile371) (**Fig. 1C**), while the polar and charged residues (Arg349, Lys353, Asp358) (**Fig. 1D**) can support hydrogen-bonding, electrostatic and π-mediated interactions. Within these binding pockets, the coexistence of hydrophobic sidewalls (**Fig. S1A**) and charged residues (**Fig. S1B**) supports an amphipathic binding environment suitable for ligand accommodation. Recent cryo-EM structures show positron emission tomography (PET) radiotracers (MK-6240, APN-1607, and GTP-1) engaging these interactions within the CSP [49–51].

**Fig. 1.**
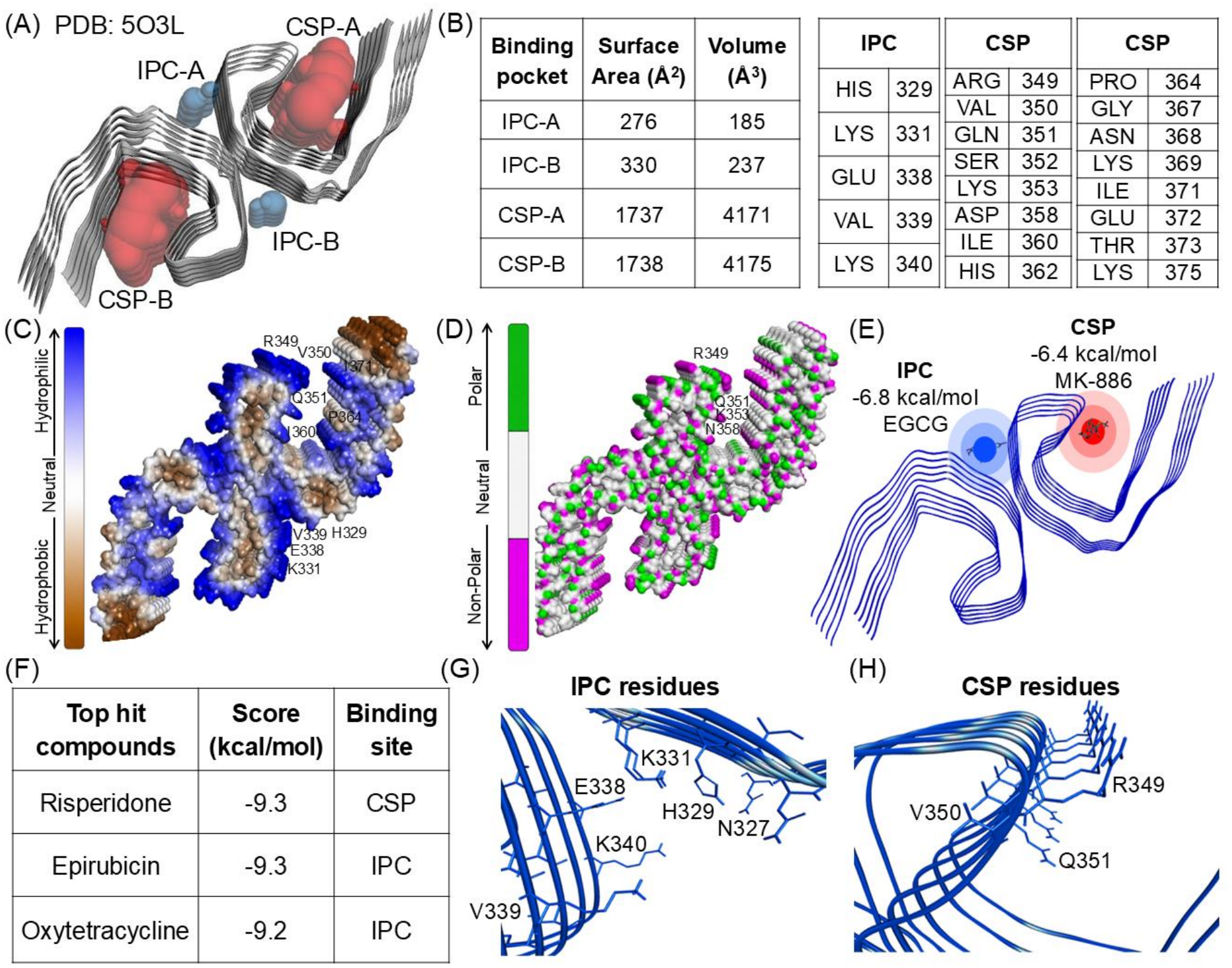
Defining molecular interaction sites within tau assemblies and identification of small-molecule modulators of tau aggregation. (A) CASTp surface-pocket mapping defines the two inter-protofilament clefts (IPC-A/B, blue) and the two C-shaped pockets (CSP-A/B, red) as molecular interaction sites within the tau PHF assembly identified in AD (PDB: 5O3L). (B) Surface area, volume, and pocket-defining residues of IPC and CSP sites. (C) Topology mapping of tau PHF illustrates hydrophobic (brown) and hydrophilic (blue) regions, with representative residues labeled. (D) Surface polarity analysis illustrates nonpolar (magenta) and polar (green) regions, with representative residues labeled. (E) Molecular docking of the positive controls EGCG (blue) in IPC and MK-886 (red) in CSP. (F) A list of top hit compounds and their docking scores (kcal/mol) and binding sites on the tau PHF assembly. (G-H) Key interacting residues of IPC and CSP.

To establish a molecular docking and virtual screening workflow and benchmark compound engagement within IPC and CSP regions of the tau assembly, we first performed docking using two small-molecule positive controls which are known to inhibit (EGCG) [26] or enhance (MK-886) [16] tau aggregation and exert neuroprotective effects. EGCG interacts with the IPC with a docking score of -6.8 kcal/mol (**Fig. 1E**), consistent with the pose and interactions reported in cryo-EM results [26]. On the other hand, MK-886 interacts with the CSP with a score of -6.4 kcal/mol (**Fig. 1E**). Both positive controls provide reference points for binding pose plausibility and interaction profiles. For target and workflow validation, we conducted virtual screening of 600 small molecules from the NIH Clinical Collection chemical library, comprising curated drug candidates with established pharmacological properties and clinical validation, facilitating opportunities for drug repurposing. Consistent with the observations from the positive controls, top-ranked compounds preferentially interact with the IPC or the CSP. We selected the top three hit compounds, risperidone, epirubicin, and oxytetracycline, based on a docking energy threshold of lower than -9.0 kcal/mol (**Fig. 1F**). Small molecules docking at the IPC involved key residues Asn327, His329, Lys331, Glu338, Val339 and Lys340 (**Fig. 1G**), whereas those interacting at the CSP involved key residues Arg349, Val350 and Gln351 (**Fig. 1H**). Although the CSP is lined by 16 residues, the hits contacted only these three, which lie at the pocket entrance. The entrance is polar and charged, formed mainly by Arg349, Gln351, Lys353 and Asp358 (**Fig. 1D**), and can form hydrogen bonds and π-interactions with the polar hit compounds, whereas the deeper hydrophobic residues Val350, Ile360, Pro364 and Ile371 (**Fig. 1C**) were largely not contacted. However, recent cryo-EM structures of tau PET tracers MK-6240, APN-1607 and GTP-1 show that ligands can reach deeper into this pocket, engaging Gln351, Lys353 and Ile360 [50,51]. This could be potentially due to these tracers are small, flat aromatic systems that stack along the protomer axis and can contact Ile360 through van der Waals interactions, whereas our hits are larger and more polar.

### Docked poses and residue-level interaction analysis of small-molecule hit compounds

To examine how the positive controls and hit compounds interact with tau protomers, we analyzed their docked poses and generated 2D interaction maps showing molecular contacts within 3.5 Å. At the IPC, EGCG formed H-bonds and π-cation interactions involving His329, Lys331, Glu338, Val339 and Lys340 (**Fig. 2A**). These interactions are consistent with the cryo-EM structure of EGCG-bound, AD brain-derived tau PHF, which showed that EGCG binds to the same region and disrupts the Glu338-Lys340 charge pairing that stabilizes stacked tau protomers [26]. The agreement between our docking and the experimental structure, both in binding site and in contacting residues, supports the workflow. On the other hand, MK-886 interacted with the CSP, contacting R349, Val350, and Gln351 at the pocket entrance through van der Waals and π-alkyl interactions rather than H-bonds (**Fig. 2B**), similar to the binding pocket occupied by the tau PET radiotracers [49,51], suggesting that the CSP accommodates small molecules that bind without extensive polar contacts. The distinct binding sites of EGCG and MK-886 are consistent with their opposing effects on tau aggregation in which EGCG inhibits aggregation [26], where MK-886 promotes aggregation while exerting neuroprotective effects [16]. The IPC and CSP sites may therefore correspond to two mechanisms of action of modulating tau assembly.

**Fig. 2.**
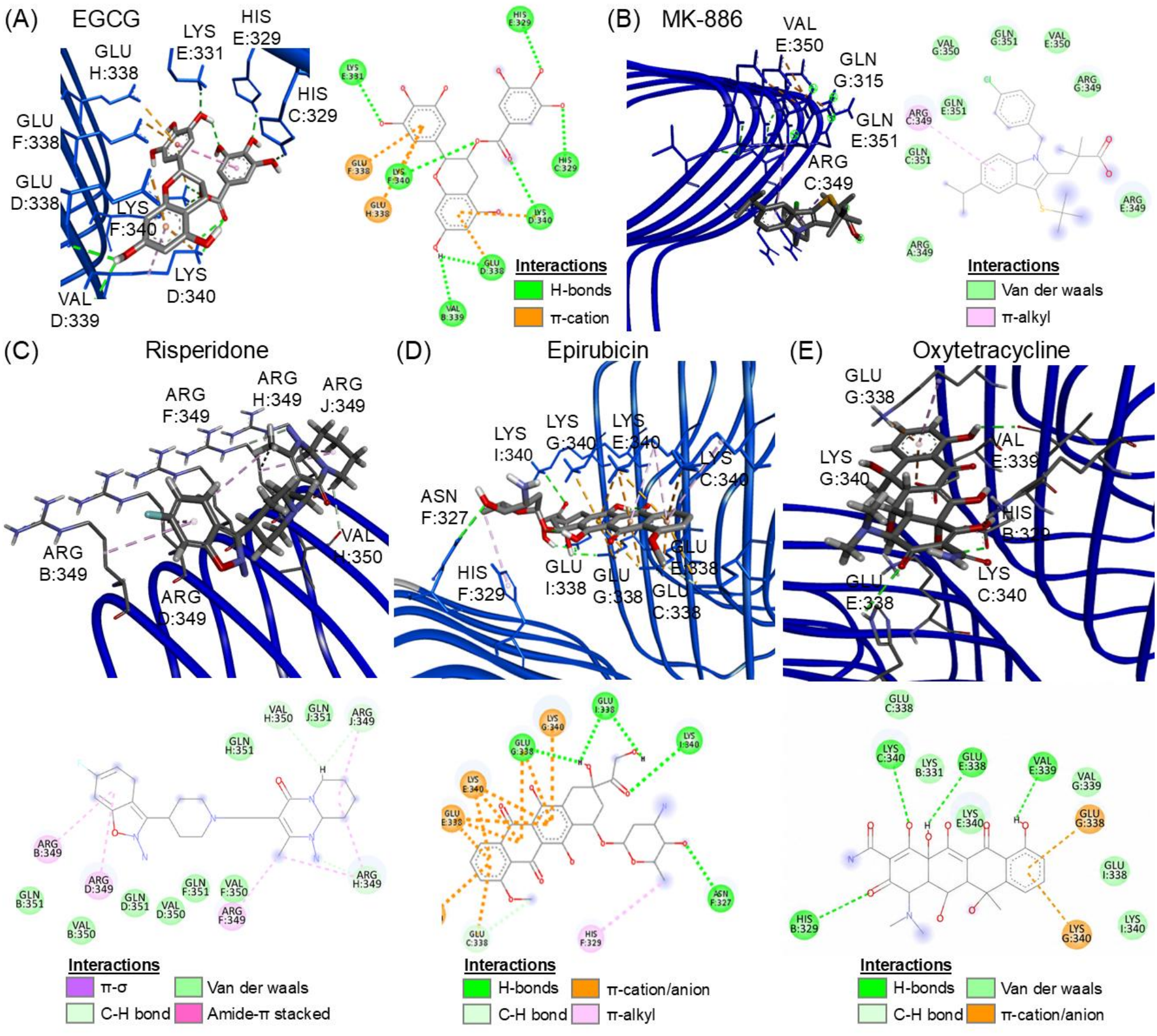
Docking poses and interaction maps of the positive controls and top hit compounds. (A-F) 3D docked poses and 2D interaction maps of (A) EGCG at the IPC, (B) MK-886 at the CSP, (C) risperidone at the CSP, (D) epirubicin at the IPC, and (E) oxytetracycline at the IPC. Residues are labeled by chain, and interaction types are color-coded in the legend keys.

Among the hit compounds, risperidone contacted Arg349, Val350 and Gln351 in the CSP through van der Waals and C-H bond as well as π-sigma and amide-π stacking interactions (**Fig. 2C**), resembling MK-886. Epirubicin interacted with the IPC and was stabilized by H-bonds and C-H bonds as well as π-cation and π-alkyl contacts with Asn327, His329, Glu338, and Lys340 (**Fig. 2D**), closely matching the EGCG pose. Oxytetracycline engaged the Glu338-Lys340 motif through hydrogen bonds from their hydroxyl and amide groups and interacted with the other IPC residues through van der Waals and C-H bond as well as π-cation contacts (**Fig. 2E**). These binding modes suggest that compounds engaging the IPC may destabilize inter-protomer contacts like EGCG, whereas those engaging the CSP may remodel the tau assembly like MK-886. As docking captures only a rigid and static snapshot of the tau assembly, we used MD simulations to examine how small-molecule positive controls and hit compounds, which bind at distinct sites and orientations, interact with tau assembly over time.

### MD simulations reveal compound-specific remodeling of tau aggregates

To test how small-molecule binding affects tau assembly, we simulated tau PHF alone as a control and the assembly with EGCG and MK-886 and the three hit compounds for 50 ns in a physiologically relevant environment. We first assessed how binding of small molecules influences the flexibility of the tau assembly. Residue-level flexibility rose with all compounds. Mean RMSF increased modestly with EGCG and MK-886 (∼18-20 Å), intermediately with epirubicin and risperidone (∼24-27 Å) and strongly with oxytetracycline (∼48-50 Å), compared with ∼2 Å for the assembly alone (**Fig. 3A**). Plotting mean RMSF against its variance showed that heterogeneity distinguished compounds with similar global flexibility. MK-886 was more heterogeneous than EGCG, while epirubicin was more heterogeneous than risperidone, suggesting that MK-886 and epirubicin concentrate mobility in specific segments, whereas EGCG and risperidone soften the assembly more uniformly (**Fig. 3B**). Oxytetracycline showed high but comparatively smooth profiles, consistent with a broad loosening of the tau assembly (**Fig. 3B**).

**Fig. 3.**
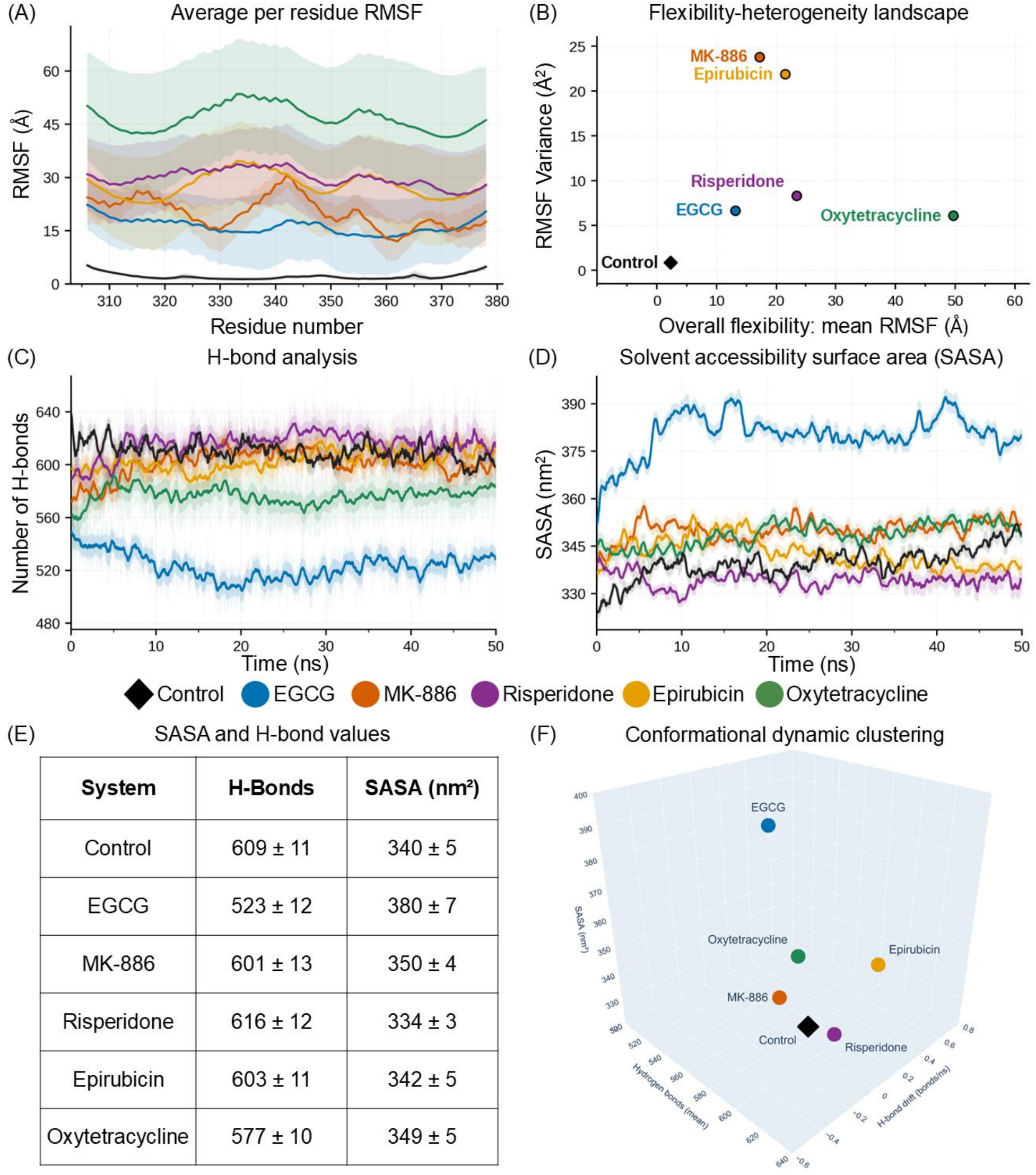
Molecular dynamics (MD) simulations reveal compound-specific changes in the stability and flexibility of the tau assembly. (A) RMSF per-residue shown as running means with shaded variability along the tau sequence over the entire period of MD simulation (50 ns) for the tau PHF assembly alone (control) and with EGCG, MK-886, risperidone, epirubicin, and oxytetracycline. (B) Flexibility-heterogeneity landscape of mean RMSF versus RMSF variance. (C) Number of hydrogen bonds (H-bonds). (D) Solvent-accessible surface area (SASA). (E) H-bonds and SASA values for each system (mean ± SD). (F) Conformational dynamic clustering of positive controls and hit compounds based on SASA, H-bonds, and H-bonds drift over time.

We next quantified hydrogen bonding interactions and solvent accessibility (SASA) to evaluate the effect of small molecules on the interaction stability, structural compactness, and conformational changes of tau assembly. The tau assembly alone kept a stable β-sheet architecture with 609 ± 11 H-bonds and a SASA of 340 ± 5 nm^2^ (**Fig. 3C-E**). Two compounds drastically reduced the H-bond network and increased the SASA, with EGCG having H-bonds of 523 ± 12 and a SASA of 380 ± 7 nm^2^ and oxytetracycline having H-bonds of 577 ± 10 and a SASA of 349 ± 5 nm^2^, indicating structural relaxation and opening of the assembly (**Fig. 3C-E**). The H-bond loss with EGCG is consistent with its reported disruption of hydrogen bonds and steric-zipper contacts between stacked tau molecules [26], and with previous MD studies in which a single EGCG molecule bound at this cleft increased the separation between tau molecules for the duration of the simulation and destabilized Lys340 and its surrounding residues [48]. In contrast, the other three compounds preserved the H-bond network with SASA close to the tau assembly alone, with risperidone having H-bonds of 616 ± 12 and a SASA of 334 ± 3 nm^2^, epirubicin having H-bonds of 603 ± 11 and a SASA of 342 ± 5 nm^2^, and MK-886 having H-bonds of 601 ± 13 and a SASA of 350 ± 4 nm^2^ (**Fig. 3C-E**), suggesting that the steric-zipper scaffold remained largely intact. Risperidone was the only compound to slightly increase H-bonds and decrease SASA relative to the assembly alone, consistent with potential assembly remodeling with a more compact fold. As compared to the tau assembly, both epirubicin and MK-886 slightly decrease H-bonds and increase SASA, suggesting potential remodeling or conformational changes with reduced structural compactness and increased flexibility.

To integrate these metrics, we mapped each system by mean SASA, mean H-bond count, and H-bond drift as defined by the slope of the H-bond counts over the simulation. Interestingly, the compounds were clustered by their binding sites and potential mechanisms of action. MK-886 and risperidone, which interact with the CSP, clustered closest to the tau assembly alone, with SASA and H-bond counts and drift comparable to the control (**Fig. 3F**). In contrast, epirubicin and oxytetracycline occupied intermediate positions, retaining most of the network while showing increased flexibility. EGCG was the most displaced, both losing a substantial fraction of H-bonds and gaining solvent exposure (**Fig. 3F**). These analyses suggest that compounds engaging the IPC destabilized the inter-protomer interface to differing degrees, from mild (epirubicin) through intermediate (oxytetracycline) to strong (EGCG), while compounds engaging the CSP (MK-886 and risperidone) left the H-bond network intact and instead redistributed flexibility within the assembled fold (**Fig. 3F**). The MD simulation results suggest two distinct modes of action with IPC binders (EGCG, epirubicin, and oxytetracycline) destabilizing the assembly or inhibiting aggregation, whereas CSP binders (MK-886 and risperidone) promote conformational remodeling without disassembly.

### Predicted physiochemical properties and pharmacophore similarity analysis of hit compounds

To understand the pharmacological properties of the hit compounds, we first compared their structures and physicochemical profiles using SwissADME (**Fig. S2-6**) [42]. In the bioavailability radar plots of all the small molecules, EGCG (**Fig. 4A**), epirubicin (**Fig. 4B**), and oxytetracycline (**Fig. 4C**) exceeded the polarity limit, reflecting their extensive hydroxylation, and MK-886 (**Fig. 4D**) exceeded the lipophilicity and solubility limits. Importantly, risperidone was the only compound whose parameters consistently remained within the predefined optimal range (**Fig. 4E**). To identify mechanistic similarities among structurally related small molecules, we conducted pairwise comparisons to establish whether compounds with high structural similarity exert their effects through shared mechanisms of tau modulation. Pairwise 3D pharmacophore similarity shows that EGCG, epirubicin, and oxytetracycline are moderately to highly similar (0.75-0.87) (**Fig. 4F**). MK-886 was dissimilar to all compounds (0.37-0.50) except risperidone (0.70), and risperidone has intermediate similarity to the rest (0.55-0.70) (**Fig. 4F**). Consistent with MD simulation results, these findings support two distinct clusters (cluster 1: EGCG, epirubicin, and oxytetracycline; cluster 2: MK-886 and risperidone) of structurally similar compounds with distinct mechanistic profiles.

**Fig. 4.**
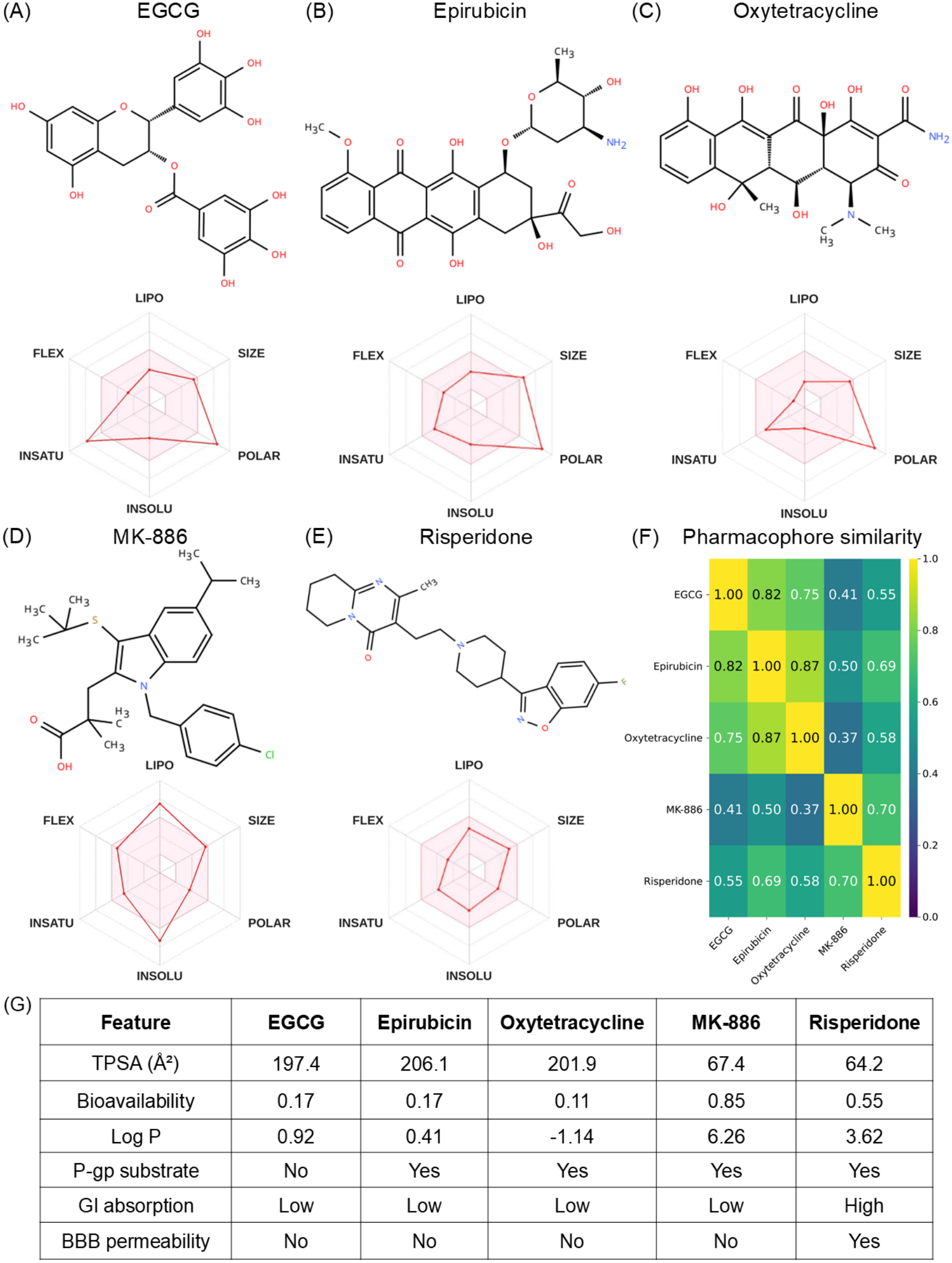
Chemical structures and in silico ADME profiling of the controls and top NCC hits. (A-E) 2D structures with bioavailability radar plots of EGCG, epirubicin, oxytetracycline, MK-886, and risperidone respectively. The shaded area marks the optimal range for each property. (F) Heatmap of pairwise 3D pharmacophore similarity among the compounds. (G) Predicted topological polar surface area (TPSA), bioavailability score, lipophilicity (Log P), P-gp substrate status, gastrointestinal (GI) absorption, and blood-brain barrier (BBB) permeability.

To assess the pharmacological properties and potential clinical applications of these compounds, we evaluated key physicochemical features associated with absorption, distribution, metabolism, and excretion (ADME), as well as drug-likeness (**Fig. 4G**). Topological polar surface area (TPSA) prediction provides an initial clustering of the compounds with EGCG, epirubicin, and oxytetracycline having TPSA values of 197-206 Å^2^, far above the ∼90 Å^2^ limit generally required for brain-penetrant compounds [52], whereas MK-886 (67 Å^2^) and risperidone (64 Å^2^) are both at the acceptable range. Lipophilicity then provides a distinction between these two compounds with risperidone having a moderate Log P (3.62), while MK-886 was excessively lipophilic (6.26), consistent with the radar plot showing that MK-886 exceeded the lipophilicity and solubility limits (**Fig. 4D**) [53]. Importantly, both MK-886 (0.85) and risperidone (0.55) are ranked with the highest bioavailability score as compared to 0.11-0.17 for all other compounds. With both MK-886 and risperidone being P-gp substrates, risperidone is the only compound with high predicted GI absorption and BBB permeability.

These predictions are consistent with published studies. Polar compounds show poor brain penetration with EGCG having very low oral bioavailability and limited BBB passage [54], and epirubicin and oxytetracycline are excluded from the central nervous system (CNS), consistent with their high TPSA values (197-206 Å^2^) and predicted P-gp efflux [55]. On the other hand, MK-886 has shown CNS activity in vivo, where systemic administration to APP/PS1 mice improved cognitive and emotional performance in the Y-maze and Morris water maze [56], indicating that it reaches the brain in sufficient quantity despite its high predicted lipophilicity and P-gp substrate status. Finally, risperidone has been reported to be a brain-penetrant antipsychotic that acts primarily through dopamine D2 and serotonin 5-HT2A receptor antagonism in the brain. PET imaging in patients receiving oral clinical doses of risperidone shows ∼75-85% striatal D2 receptor occupancy, confirming brain entry in humans [57,58]. In mice, risperidone has also been shown to cross the BBB and produces measurable CNS occupancy, although its brain-to-plasma ratio is 6-17 fold lower than in P-gp-deficient animals [59,60], indicating that efflux limits but does not prevent its brain exposure. Overall, risperidone exhibits the most favorable drug-like profile, combining low polarity, moderate lipophilicity, high absorption, and strong BBB permeability, supporting its potential for future translational applications.

### Functional effect of hit compounds and proposed mechanisms of action targeting tau aggregation

To determine whether the identified small molecules alter spontaneous tau self-association and oligomerization, we tested their effects in modulating an established tau FRET biosensor expressed in HEK293 cells [16,46]. Our results showed that EGCG, epirubicin, oxytetracycline, and MK-886 reduce FRET, while risperidone increases FRET (**Fig. 5A**), suggesting that these compounds are either altering tau-tau interaction or perturbing tau conformational ensembles. The FRET reduction by EGCG is consistent with its known inhibition of tau aggregation [48], while signal reduction by MK-886 corroborates with our previous report showing its binding and perturbation of tau conformations [16]. To examine how the observed changes in the FRET biosensor correspond to tau aggregation, we then performed ThT assay using purified K18 tau proteins co-treated with heparin and respective compounds to observe their effects in modulating tau aggregation. We found that epirubicin, and oxytetracycline, together with the known inhibitor EGCG, prevent heparin-induced tau aggregation (**Fig. 5B**). On the other hand, risperidone promotes tau aggregation to a similar extent as the positive control MK-886 (**Fig. 5B**), which has been reported to remodel tau into a non-toxic conformation that is more prone to aggregation [16]. To evaluate the functional efficacy of all compounds, purified K18 tau proteins incubated with or without the respective compounds were treated to SH-SY5Y neuronal cells, followed by the assessment of cell viability via MTT assay. All aggregation inhibitors, EGCG, epirubicin, oxytetracycline, significantly reduce tau-induced toxicity, resulting in increased cell survival (**Fig. 5C**). Interestingly, MK-886 and risperidone appeared to have differential effects on tau conformations, although both compounds promoted aggregation and exerted neuroprotective effects (**Fig. 5C**), indicating that the extent of aggregation alone does not determine toxicity. Risperidone increased FRET signal of the tau biosensor cells and was the only compound to tighten the H-bond network while reducing solvent exposure, suggesting the formation of a compact assembly that can trap soluble tau species such as toxic oligomers. On the other hand, MK-886 reduced FRET signaling of the tau biosensor cells and had slight decrease in H-bonds and increase in solvent exposure, suggesting its perturbation of tau oligomers to adopt an open and extended conformation that are aggregation-prone but non-toxic, potentially sequester toxic oligomers into inert aggregates, thus improving cell viability.

**Fig. 5.**
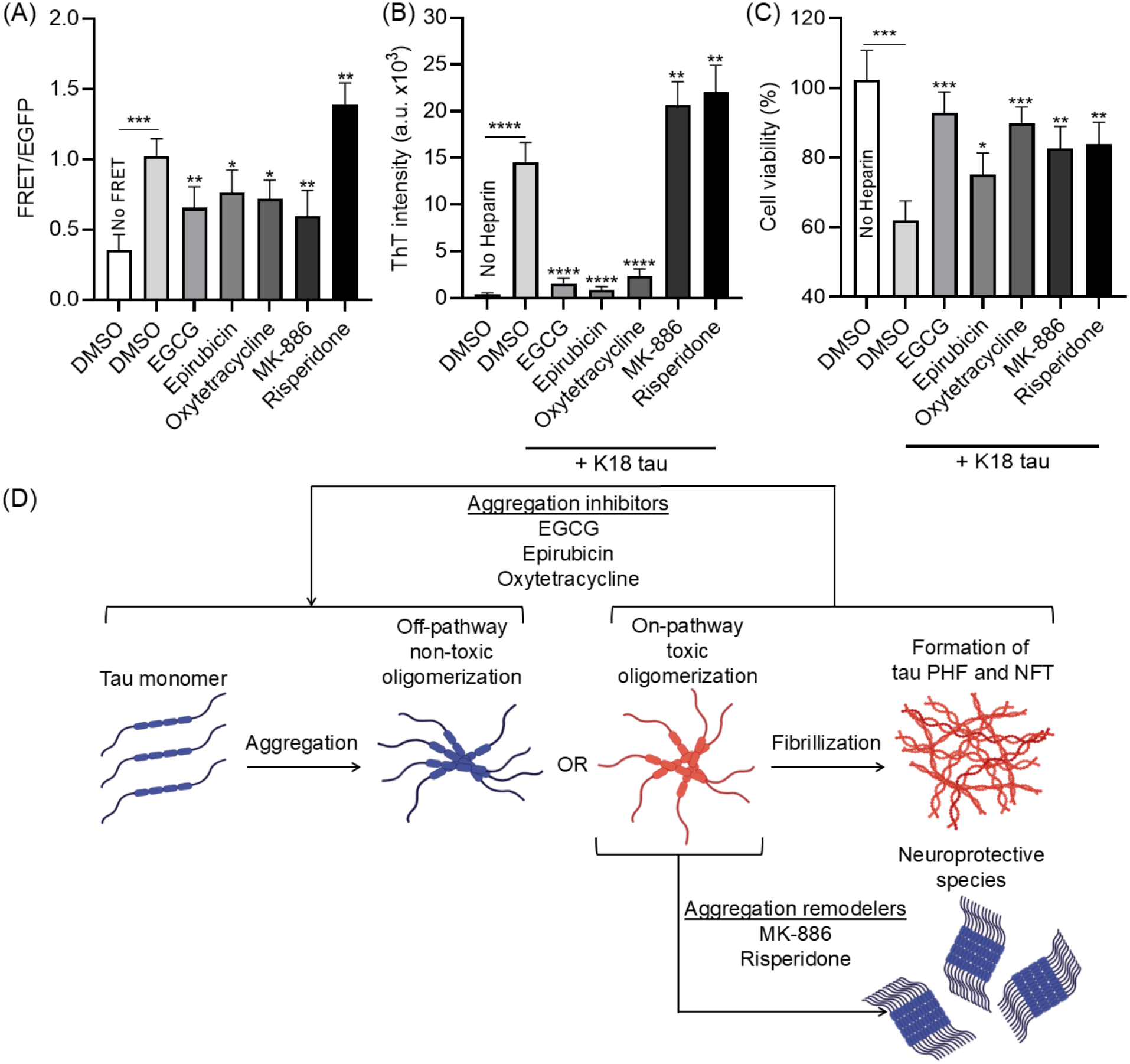
Functional effects of hit compounds and proposed mechanism of tau aggregation inhibitors and remodelers. (A) Tau spontaneous oligomerization as characterized by FRET measurements in HEK293 cells expressing 2N4R tau FRET biosensors with and without respective compound treatment (10 µM). (B) ThT fluorescence intensity of heparin-induced purified K18 tau aggregation with and without respective compound treatment (100 µM). (C) Viability of SH-SY5Y cells treated with purified K18 tau species with and without respective compound treatment (10 µM) as measured by MTT assay. (D) Proposed mechanisms of small-molecule inhibitors and remodelers of tau aggregation with non-toxic species shown in blue and toxic species shown in red. Data shown are means ± SD and *P<0.05, **P<0.01, ***P<0.001, ****P<0.0001.

Our findings extend the reported anti-amyloidogenic and protein aggregation-modulating activities of anthracyclines (e.g., epirubicin) to tau. Previous studies have demonstrated that anthracycline compounds can interact with amyloid fibrils and interfere with their formation. For example, 4′-iodo-4′-deoxydoxorubicin, an iodinated doxorubicin analogue, was shown to bind several types of natural amyloid fibrils, including amyloid-β, and inhibit amyloid fibrillogenesis [61,62]. More directly relevant to tau, doxorubicin has been reported to inhibit fibrillization of the tau RD peptide, prevent the formation of seed-competent aggregates, and attenuate their seeding activity in tau-RD P301S FRET biosensor cells. These effects were attributed to interactions with the VQIVYK motif or the region surrounding Cys322 [63]. Given that epirubicin is a 4′-epimer of doxorubicin, its potential to modulate tau aggregation is consistent with the previously reported activity of this anthracycline class. Our findings provide the first evidence that epirubicin inhibits tau aggregation, extending the reported activity of doxorubicin to a closely related anthracycline and identifying epirubicin as a potential candidate for further investigation as a tau aggregation modulator. Tetracyclines represent another class of compounds with established anti-amyloidogenic properties beyond their conventional antibiotic activity. Members of this class have been reported to inhibit amyloid formation and promote the disassembly of preformed amyloid fibrils, including those formed by amyloid-β [64]. Doxycycline, a member of the tetracycline family, has been shown to reduce heparin-induced aggregation of both full-length 2N4R tau and the K18 RD construct in a dose-dependent manner, inhibit tau seeding in a cell-free system, and attenuate the toxicity associated with tau aggregates in cellular models [65]. Consistent with these previous findings, our observation that oxytetracycline inhibits tau aggregation further supports the broader anti-aggregation properties of tetracycline-class compounds.

In contrast, risperidone has not previously been reported to directly affect tau aggregation. In our cell-free ThT assay using purified K18 tau, its effect on tau aggregation is independent of its known antagonism of dopamine D2 and serotonin 5-HT2A receptors. This suggests a potential direct effect on tau assembly, although its indirect effect in cells cannot be excluded. Risperidone has been reported to increase inhibitory phosphorylation of GSK-3β in rodent brain [66], which could reduce tau phosphorylation. However, other studies found no changes in cortical GSK-3β expression or phosphorylation following chronic treatment [67], making the contribution of this pathway remains to be investigated. Consistent with this uncertainty, a randomized trial in patients with dementia and neuropsychiatric symptoms found no changes in cerebrospinal fluid total tau or phosphorylated tau after twelve weeks of risperidone treatment [68]. Our findings may help explain this apparent discrepancy. If risperidone alters tau assembly by promoting the formation of more compact, higher-order structures rather than reducing total tau levels, its effects on rescuing tau-related toxicity may not necessarily be reflected by changes in overall tau abundance or phosphorylation state.

Within the tau aggregation cascade, our findings place the compounds on two mechanisms of action which are inhibition and remodeling of tau aggregation (**Fig. 5D**). EGCG, epirubicin, and oxytetracycline inhibit aggregation to stabilize tau in the monomeric form or remodel toxic oligomers and fibrils into non-toxic forms. In contrast, MK-886 and risperidone promote tau aggregation while remaining neuroprotective, consistent with a possible mechanism in which tau is driven into inert and higher molecular weight species that potentially sequester toxic oligomers.

## Conclusion

The distinct mechanisms revealed by small-molecule interactions with the tau assembly, ranging from inhibition to remodeling of tau aggregation, underscore the importance of investigating these interactions as a new structural and conformational entry point for understanding the broader tau aggregation landscape beyond mature fibrils. In particular, compound interactions with assembled tau structure may reveal critical determinants governing tau assembly formation, conformational transitions, seeding competence, and the balance between neurotoxicity and neuroprotection. Structural interrogation of patient-derived tau assemblies therefore provides a framework for elucidating how small molecules influence the formation and remodeling of tau aggregation as well as the biophysical properties of different tau species throughout the aggregation cascade. Together, this strategy opens new avenues for therapeutic discovery targeting tau aggregation in AD and tauopathies, with broader potential for targeting other disease-associated intrinsically disordered proteins across neurodegenerative disorders.

## CRediT authorship contribution statement

**A.J.F.A.:** Conceptualization, Methodology, Investigation, Data curation, Formal analysis, Writing – original draft, Writing – review & editing. **J.D.Q.:** Methodology, Data curation, Formal analysis, Writing – original draft. **C.H.:** Methodology, Data curation, Formal analysis, Writing – original draft. **I.S.:** Methodology, Data curation, Formal analysis. **J.Z.:** Data curation, Formal analysis, Writing – review & editing. **C.H.L.:** Conceptualization, Methodology, Investigation, Data curation, Formal analysis, Project administration, Supervision, Resources, Funding acquisition, Writing – review & editing. All authors have approved the final version of the manuscript.

Declaration of competing interest

The authors declare that they have no known competing financial interests or personal relationships that could have appeared to influence the work reported in this paper.

## Acknowledgments

The authors acknowledge the funding sources that supported this study and thank Syracuse University Research Computing for providing computational resources and technical support.

---

**Fig. S1.**
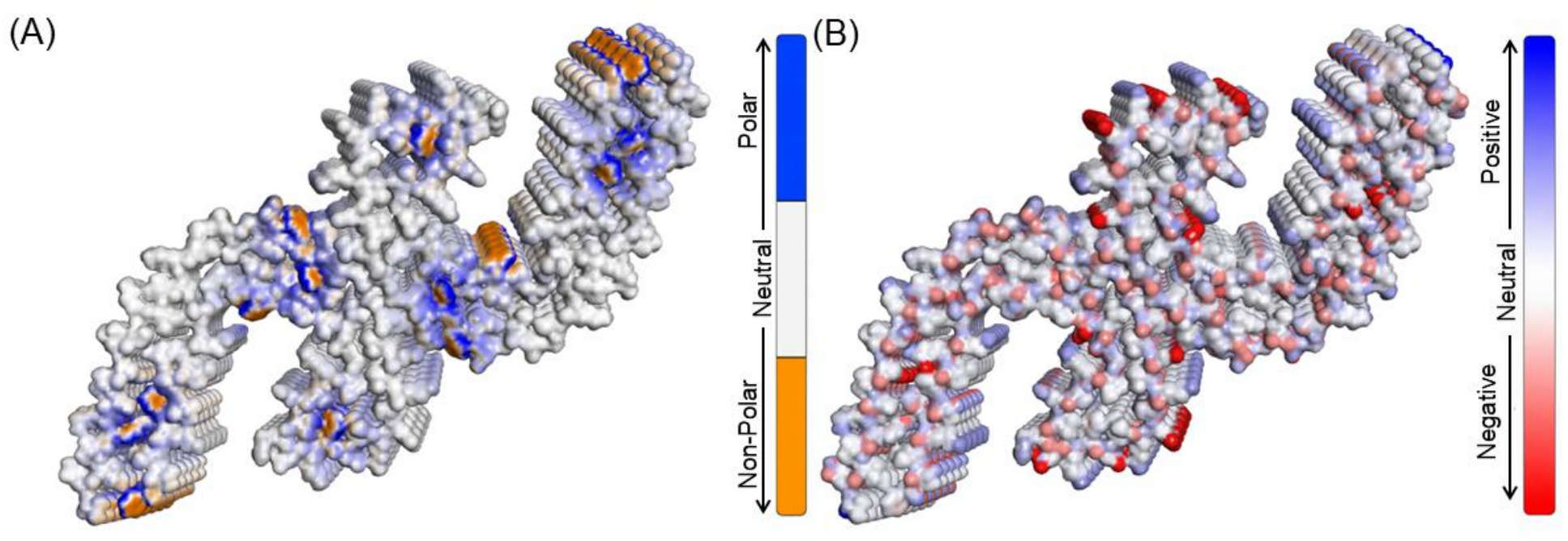
Surface-property mapping of the tau assembly binding region. (A) Hydrophobicity mapping highlighting polar and non-polar regions. (B) Electrostatic surface representation showing negatively and positively charged regions.

**Fig. S2.**
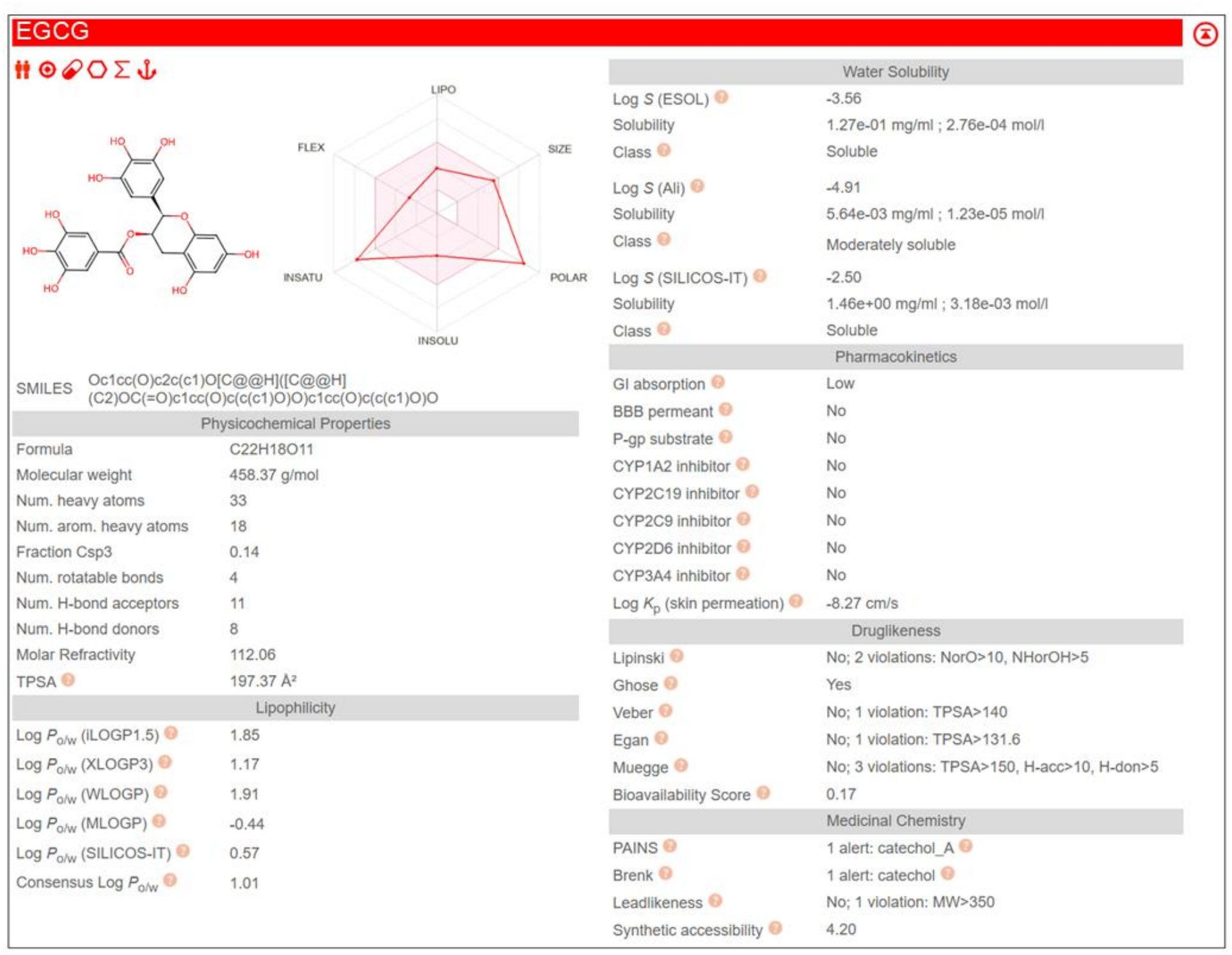
Pharmacological properties of EGCG.

**Fig. S3.**
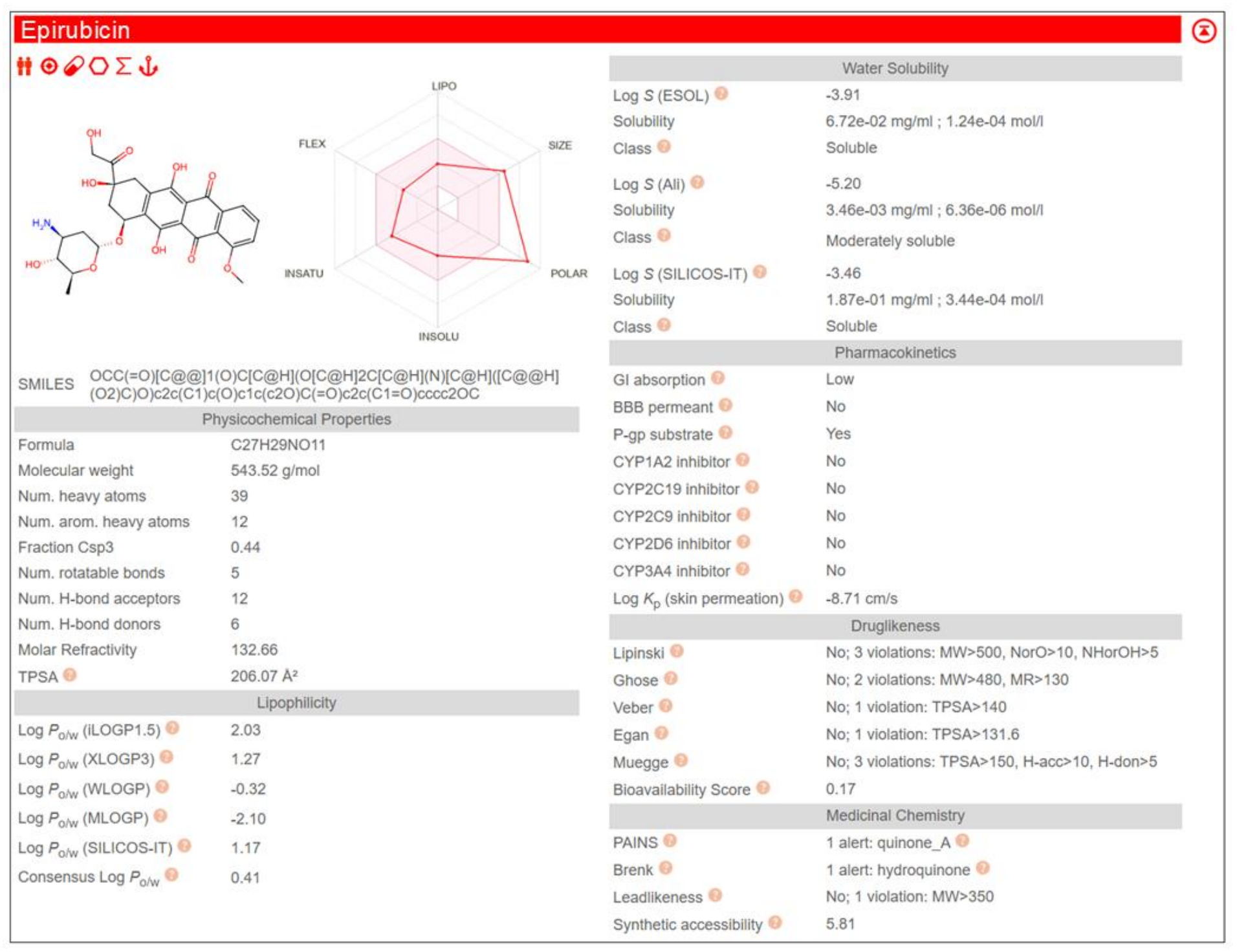
Pharmacological properties of epirubicin.

**Fig. S4.**
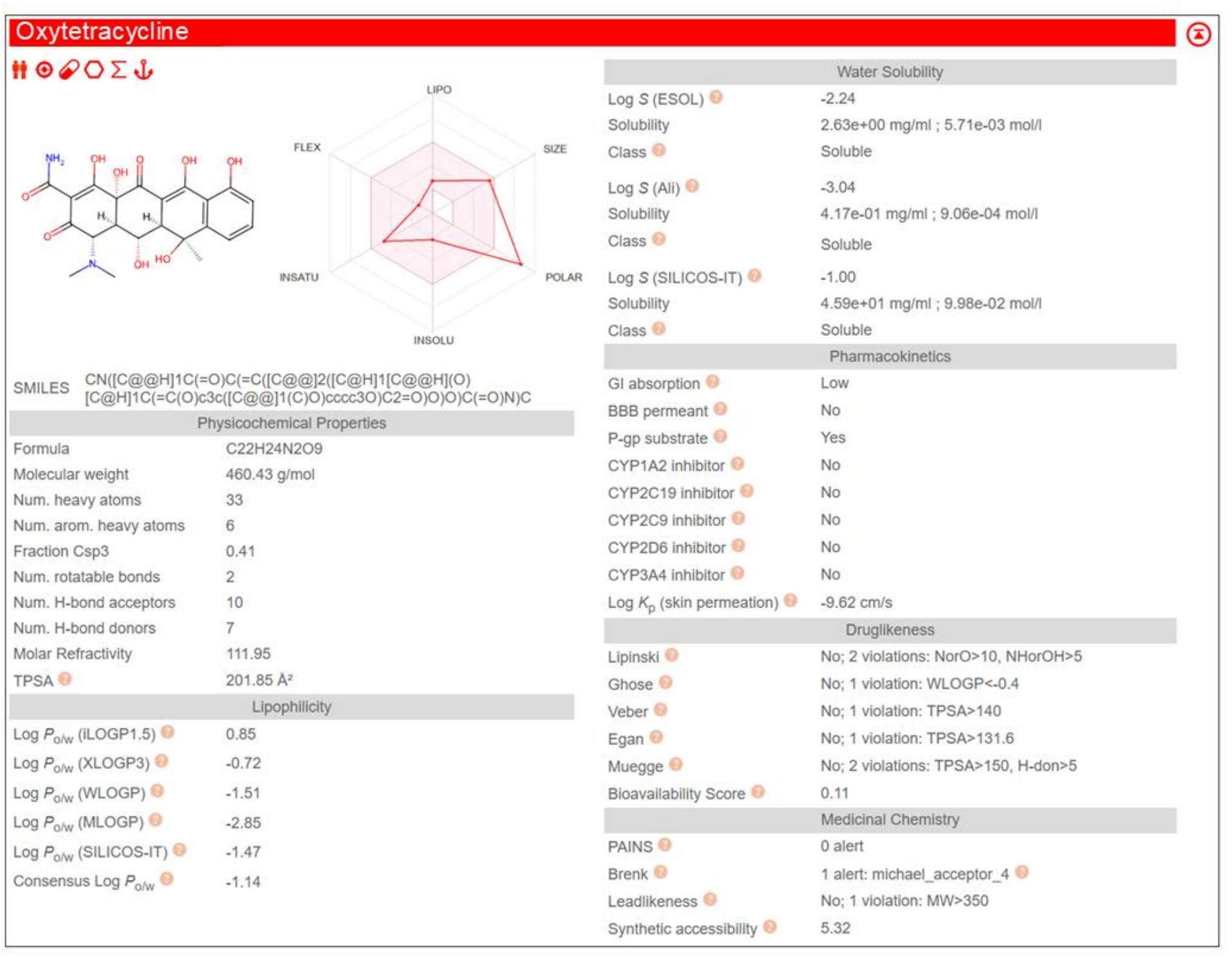
Pharmacological properties of oxytetracycline.

**Fig. S5.**
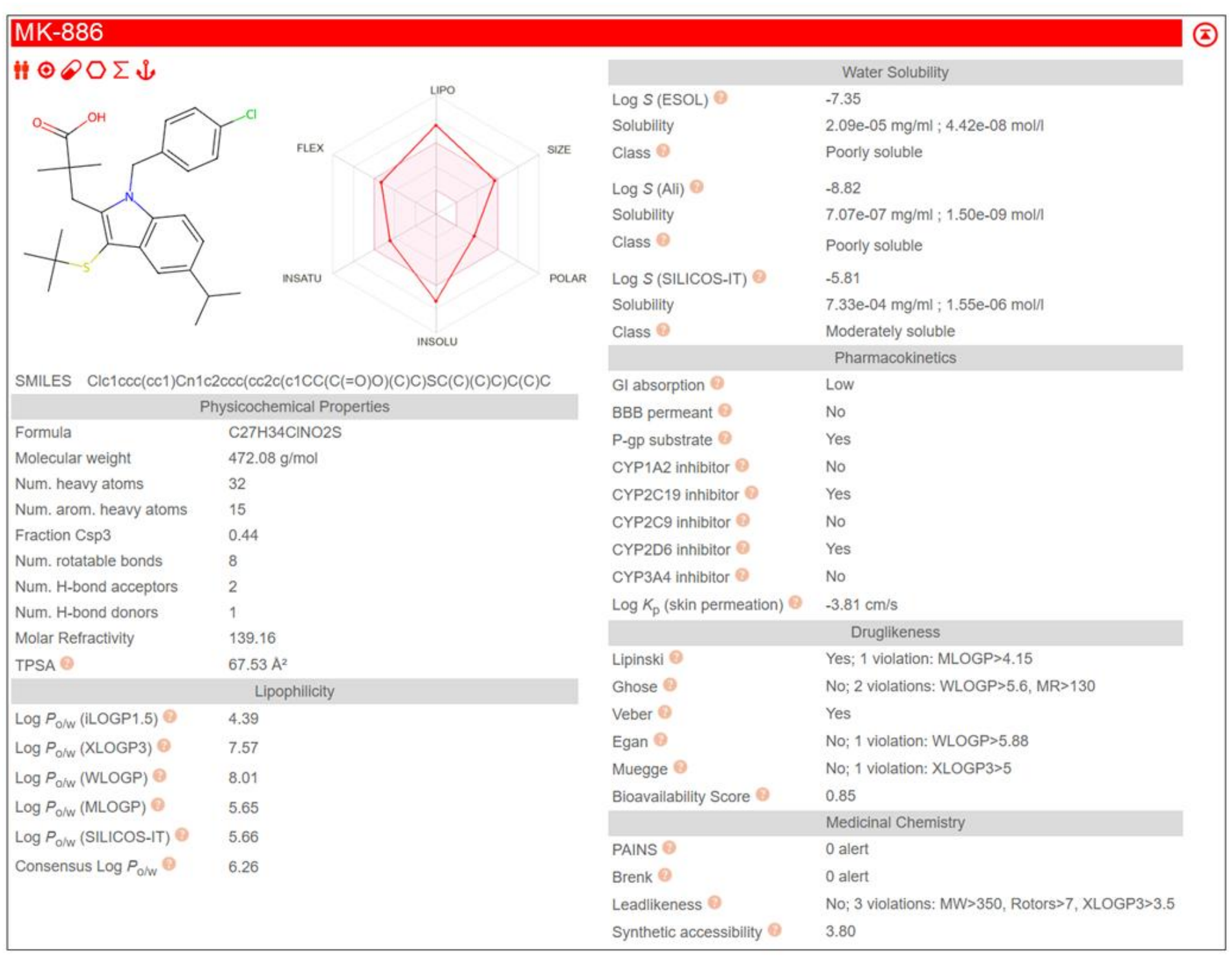
Pharmacological properties of MK-886.

**Fig. S6.**
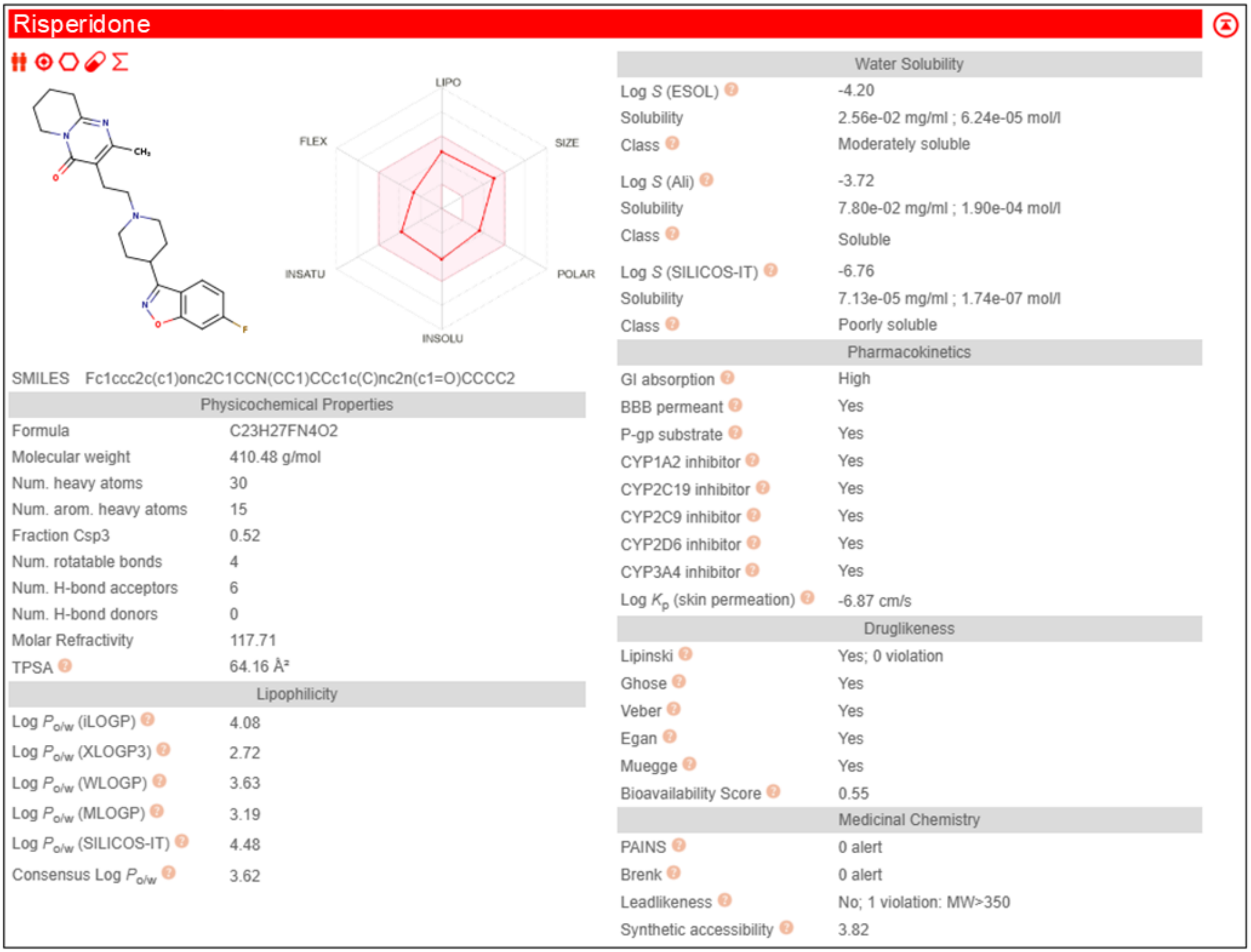
Pharmacological properties of risperidone.

